# Unveiling the impact of sociality on the evolution of longevity

**DOI:** 10.64898/2026.12.16.774503

**Authors:** Silu Lin, Ido Pen, Judith Korb

## Abstract

Sociality seems to extend lifespan. Why it does, is not well understood. We studied how the degree of sociality, in interaction with age-independent extrinsic mortality, affects lifespan evolution. We simulated three social scenarios emulating natural systems with differing degrees of helper altruisms. The altruists varied in their reproductive potential, being totipotent, pluripotent or sterile, reflecting full, partial or no chances of altruists to become reproductives. Both reproductive potential and extrinsic mortality of altruists impacted the evolution of extended lifespan in reproductives. When altruists were sterile, reproductives lived over 10 times longer than altruists, and extrinsic mortality had little impact. In contrast, when altruists were non-sterile (pluri- or totipotent) and can reproduce within the natal nest, high extrinsic mortality among altruists fostered the evolution of long lifespans of reproductives. This seemingly contradictory result that high extrinsic mortality favours long lifespan is caused by indirect fitness effects between related altruists and reproductives. Our model results align well with life history data from social species, including the long lifespan of naked mole rats and variation of longevity in diploid social insects, showing that indirect fitness effects together with extrinsic mortality must be considered to understand the evolution of longevity in social organisms.

## Introduction

Sociality seems to increase longevity (e.g., Downing *et al*., 2015; Dammann *et al*., 2022; Zhu *et al*., 2023; for a recent review, see Korb & Nehring, 2024 and references therein). Cooperatively breeding birds tend to live longer than their solitary counterparts with helpers enhancing the survival of breeders (Downing *et al*., 2015; Hammers *et al*., 2019). In mammals, the most long-lived rodents are eusocial mole rats and lifespan increases with sociality in African Bathyergid mole rats (Buffenstein & Jarvis, 2002; Dammann & Burda, 2006; Dammann *et al*., 2022). Similarly, the most extreme insect lifespans occur in eusocial insects. The queens of ants and termites can live for decades, a more than 100-fold increase in lifespan compared to their nestmate workers or a typical solitary insect (Keller & Genoud, 1997; Korb & Thorne, 2017). This raises the questions: Is there a causal relationship between sociality and longevity and if sociality enhances longevity, why.

To answer these questions, we need to understand the role of sociality in shaping the evolution of ageing. Ageing (also referred to as senescence; we use both terms interchangeably) is the decline of physiological performance with age, resulting in increased intrinsic mortality over time (López-Otín *et al*., 2013). Note, we do not include a decline of fecundity in the definition of ageing as fecundity does not necessarily decline with age in social organisms, like social insects (e.g. Heinze & Schrempf, 2012). Classical evolutionary theories suggest that ageing evolves because the force of selection against higher mortality generally declines with age (Hamilton, 1966; Flatt & Partridge, 2018). An important factor in these theories seems to be random extrinsic mortality (e.g. mortality due to unavoidable hazards), which can reduce the fitness contribution of older individuals to future gene pools (i.e., the reproductive value of older individuals), resulting in a “selection shadow” (Medawar, 1952; Hamilton, 1966; Roper *et al*., 2021). High extrinsic mortality can accelerate the decline of selection with age and lead to the evolution of faster ageing (Williams, 1957; Abrams, 1993; Day & Abrams, 2020). However, whether it does, depends on how extrinsic mortality is defined and on specific conditions like whether there is density-dependence (Abrams, 1993; Caswell, 2007; Moorad *et al*., 2019, 2020; Day & Abrams, 2020; De Vries *et al*., 2023). To avoid confusion and be explicit, we study and define extrinsic mortality as age-independent mortality coupled with density-dependence.

Regardless of extrinsic mortality, these classical theories are insufficient to explain ageing in social animals as they do not account for the influence of social interactions (Bourke, 2007; Kramer *et al*., 2016; Roper *et al*., 2021, 2023). This is problematic. In social organisms, an individual’s overall fitness depends not only on its direct fitness (the contribution of its own direct descendants to the future gene pool) but also on its indirect fitness (the differential contribution of relatives’ offspring to the future gene pool, due to the focal individual’s actions) (Hamilton, 1964). This insight, captured in inclusive fitness theory (or more popularly ‘kin selection theory’, Maynard Smith, 1964), suggests that sociality can alter selection against ageing and potentially delay it (Bourke, 2007; Ronce & Promislow, 2010; Roper *et al*., 2021, 2023; Szilagyi *et al*. 2023). Hence, an inclusive fitness view must be applied that considers the inclusive reproductive value (i.e., the genetic contributions of individuals through both direct and indirect fitness) (sensu Roper *et al*., 2023) of individuals. Previous research has suggested that extrinsic mortality can contribute to the lifespan divergency observed between altruists and reproductives in social animals (Keller & Genoud, 1997, Kramer *et al*., 2022). However, how this effect is manifested in terms of kin selection is not well understood.

Quantitative models tailored to specific social systems like haplodiploid social Hymenoptera (ants, bees, wasps) and that studied specific factors (e.g. polygyny) have provided evidence that social interactions can delay the onset of ageing and promote the evolution of longevity (Kramer *et al*., 2022; Kreider *et al*., 2022). However, we largely miss studies that apply to more common diploid organisms, like mammals, birds, or termites, and that analyse comparatively varying degrees of sociality.

In this study, we aimed to fill this gap. Using individual-based simulations, we modelled three social scenarios that are characterized by varying degrees of reproductive altruism (**Fig. 1**). They cover the social life of cooperatively-breeding birds and mammals as well as social insects with varying degrees of sociality. In each scenario, *N*_start_ social groups (hereafter, colonies) were created and each colony was composed of a pair of reproducing individuals (reproductives) and helping individuals (altruists) (**Fig. 1**). Across the social scenarios, the reproductive potential of altruists varied from zero (i.e., sterile altruists, **Fig. 1A**), partial (i.e., pluripotent altruists that can inherit the breeding position, but cannot disperse, **Fig. 1B**) to full reproductive potential (i.e., totipotent altruists, **Fig. 1C**). Accordingly, as the potential for direct fitness realization by altruists decreased (from totipotent to sterile), the relative importance of indirect fitness gains increased (Korb & Heinze, 2016; Bernadou *et al*., 2021). Within each scenario, we let lifespan evolve under different random, age-independent, extrinsic mortality conditions with density dependence. These conditions included different levels of altruist-specific age-independent mortality (*m*_A_) and colony-specific age-independent mortality (*m*_C_). Reproductive-specific age-independent mortality (*m*_R_) was kept constantly at zero, reflecting, for instance, that reproductives in social insects are very well protected in their nests and that colony death and reproductive death are linked.

**Figure 1.**
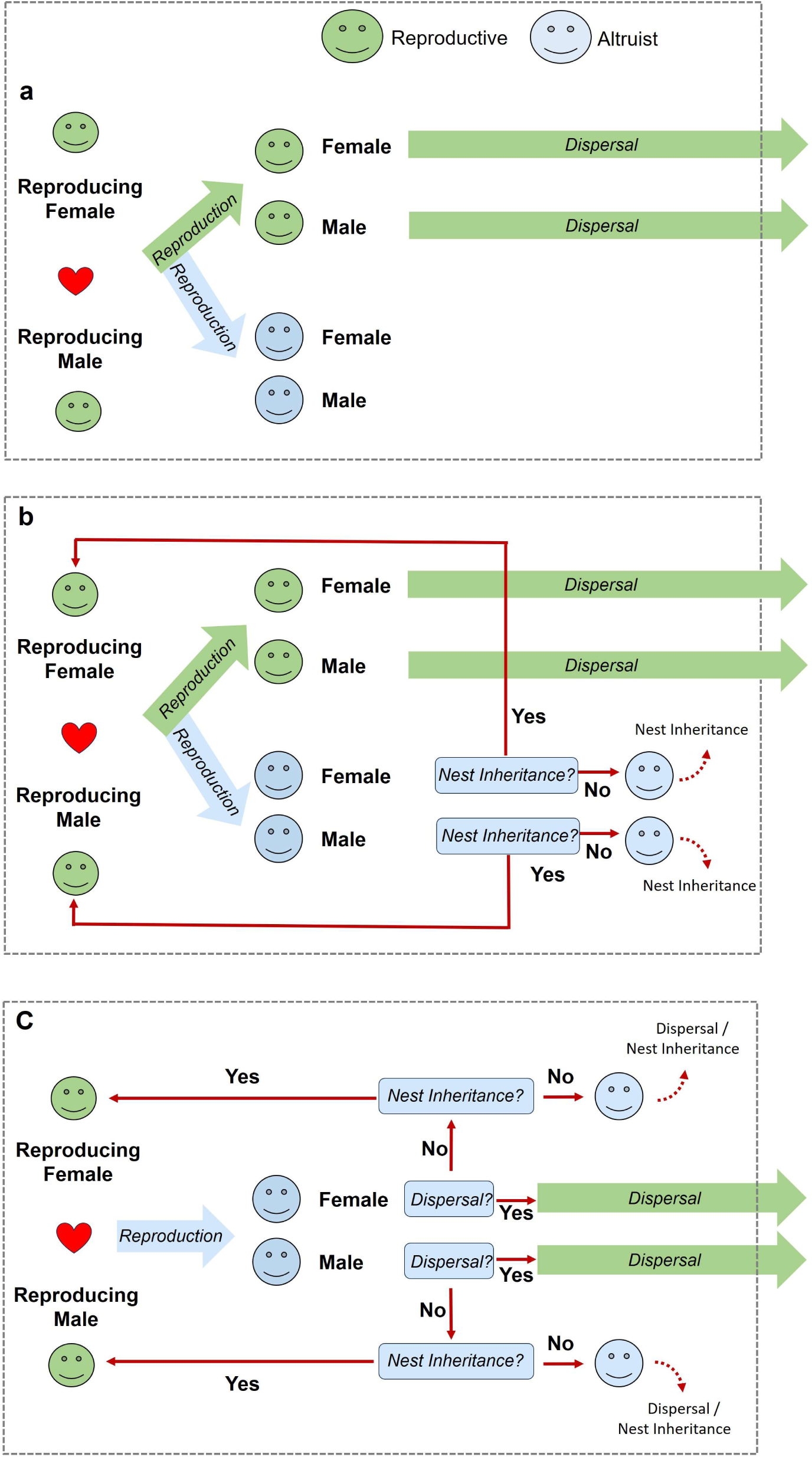
The three sociality scenarios of reproductive altruism implemented in the model. **(a)** Scenario, in which altruists are sterile and can only gain indirect fitness by helping the reproductives. **(b)** Scenario with pluripotent altruists that can become reproductives that inherit the colony but they cannot disperse to establish new colonies. **(c)** Scenario with totipotent altruists; they are young individuals from which all breeding individuals develop. After delaying their own breeding and functioning as alloparental helpers, they may either inherit the breeding position of the natal colony or disperse to found a new colony. The grey dashed lines indicate colony borders. The red dotted arrows indicate continued breeding options, if individuals remain altruists.

To measure and quantify evolved longevity for the reproductives and altruists, we calculated (i) life expectancy at birth, referred to as lifespan, representing the remaining lifetime for a newborn, and (ii) age-specific survival, quantifying the probability of an individual surviving from the current age (in years) to the next year. Higher longevity is indicated by a longer lifespan. In addition, we calculated relatedness between reproductives and altruists, as a key factor of inclusive fitness theory. Our results demonstrate the critical role of sociality, in interaction with extrinsic mortality, in facilitating the evolution of longevity in social organisms.

## Results

### Effect of altruists’ reproductive potential and extrinsic mortality on lifespan evolution

When altruists were sterile, reproductives evolved lifespans 10 to 20 times longer than those of altruists (**Fig. 2**, **Fig. 3**). Accordingly, reproductives also had slower decline of survival with age (i.e., slower ageing) (**Fig. S1**), regardless of altruist-specific mortality, *m*_A_, and colony-level mortality, *m*_C_ (statistical results in **Data S1,2**). Age-specific survival of reproductives remained high for 9-10 years before it dropped close to zero for the last 3-5 years. This indicates negligible ageing in reproductives until they reached an old age (i.e., survival remained steadily high for a long time until the last few years of life), which is supported by experimental data on social insects (Monroy Kuhn *et al*., 2021; Jaimes-Nino *et al*., 2022). In contrast, for altruists there was an increase of lifespan with *m*_A_ from 0.5 to about 1 year (**Fig. 2**), resulting in a decrease of the lifespan ratio between reproductives and altruists with increasing altruist mortality (**Fig. 3**). Age-specific altruist survival always decreased from birth, reaching nearly zero within one year (**Fig. S1**). Overall, the lifespan of altruists and reproductives was relatively unaffected by mortality; it ranged from 0.5-1 year for altruists and was about 10 years for reproductives.

**Figure 2.**
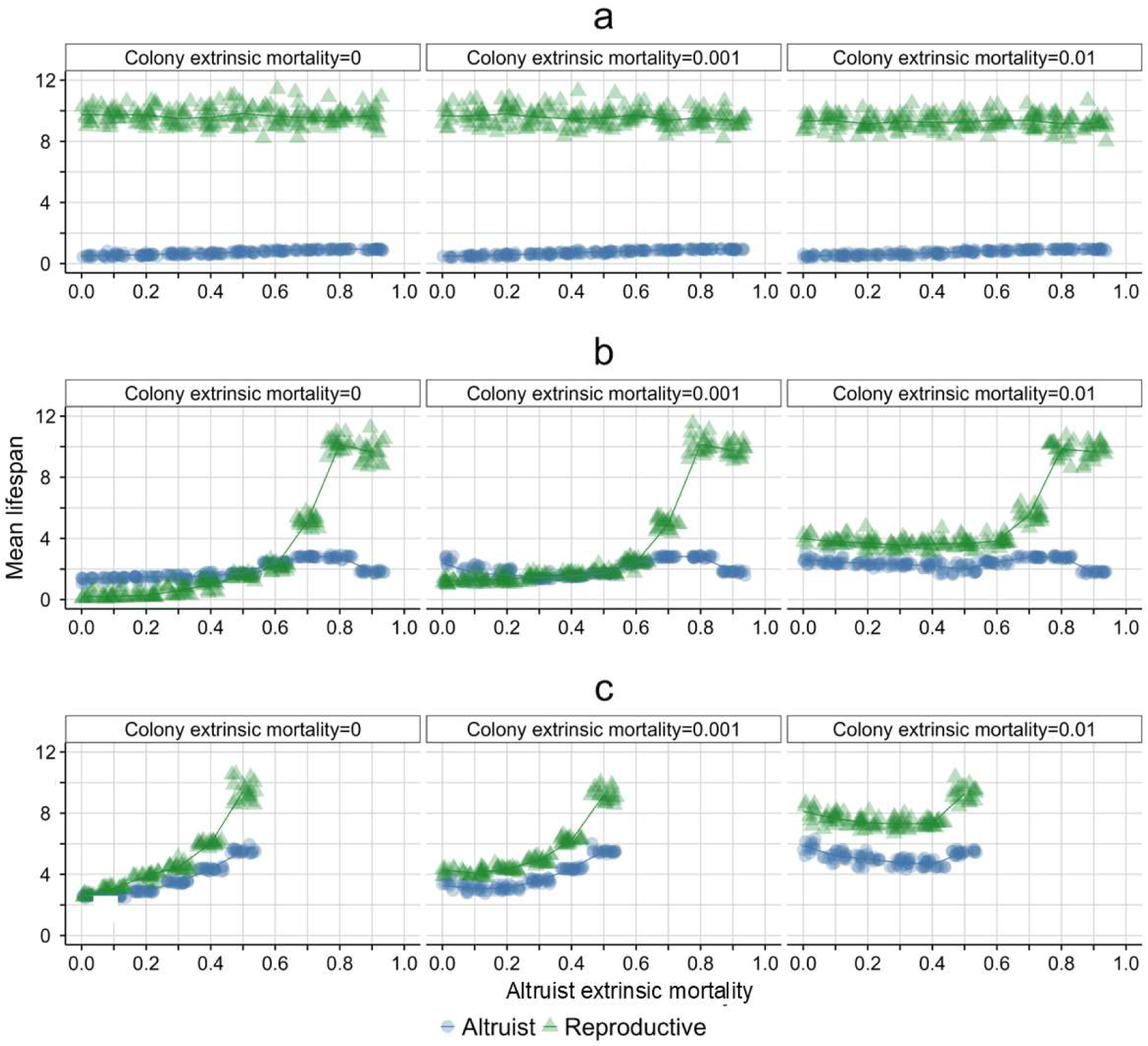
**The mean evolved lifespan for the three sociality scenarios (a) sterile altruists, (b) pluripotent altruists, and (c) totipotent altruists**. Each dot represents the mean lifespan for a reproductive (green triangle) or altruist (blue circle) across all colonies for each simulation run (n = 20 runs per combination of parameter settings). Lines connecting the dots represent the predicted values obtained from beta regression analyses.

**Figure 3.**
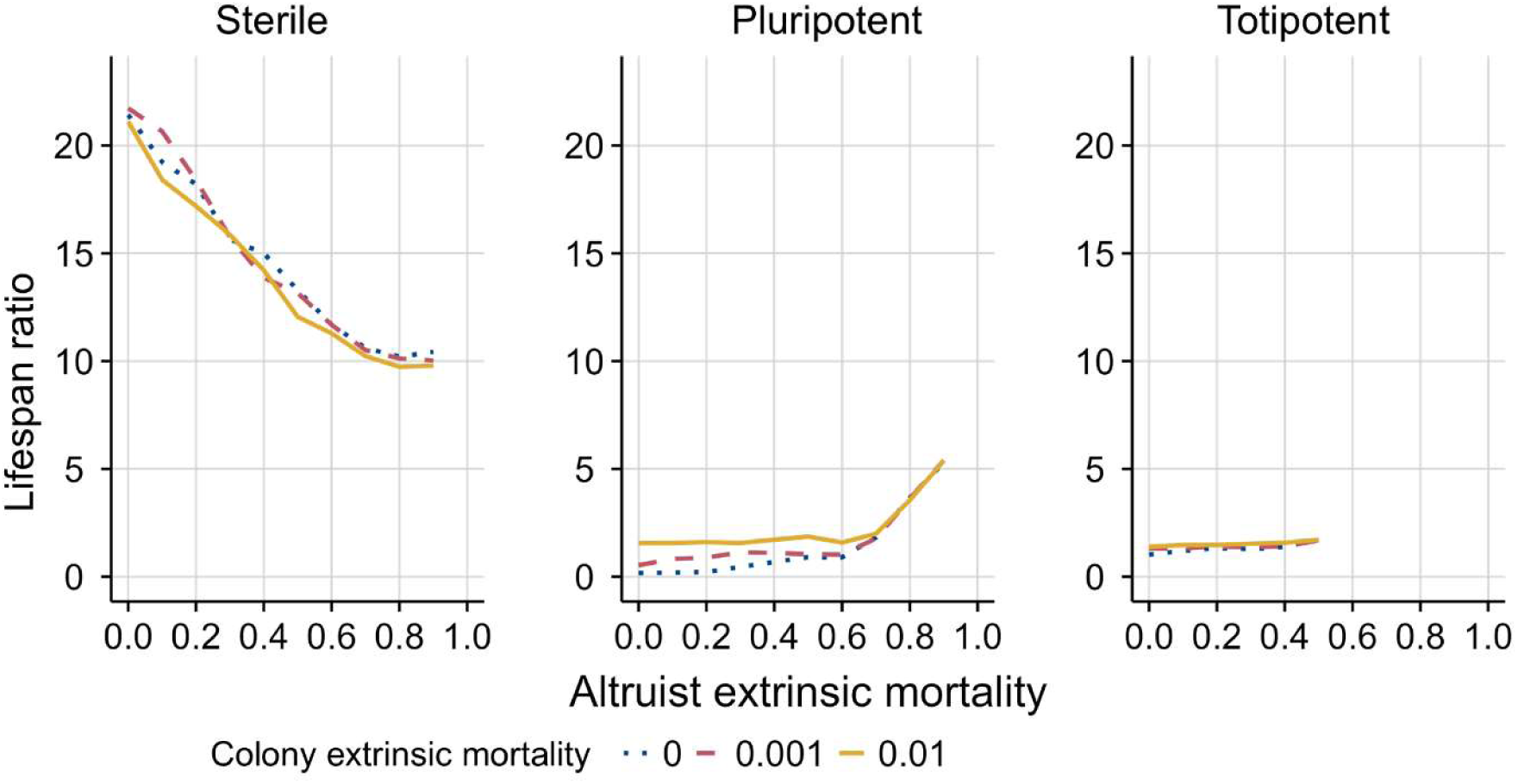
**The evolved lifespan ratios (reproductive / altruist) in different scenarios**. Lines represent the mean values from 20 simulation runs. Different colours and line types indicate different values of colony-specific extrinsic mortality.

By contrast when altruists were non-sterile, extrinsic mortality – both at the colony and the altruist level – had a stronger impact on the evolution of ageing. When altruists were pluripotent to inherit the natal breeding position but unable to disperse and found new colonies, the evolution of longer lifespans of reproductives than altruists required extrinsic mortality (**Fig. 2**, **Fig. 3, S2**). When, for instance, colony mortality, *m*_C_ was zero and altruist mortality was low (*m*_A_ < 0.4), then altruists evolved equally long or even longer lifespans than reproductives (**Fig. 2**). Increasing extrinsic mortality at both levels fostered the evolution of longer lifespans in reproductives compared to altruists with an especially steep increase of reproductives’ lifespan after *m*_A_ exceeded 0.6 (**Fig. 2**, **Fig. 3)**. Accordingly, the longevity ratio increased at this point (**Fig. 3**).

In the scenario with totipotent altruists that could develop into dispersing as well as inheriting reproductives, reproductives evolved higher lifespans and age-specific survival than altruists, except when both colony- and altruist- extrinsic mortality were zero (*m*_C_ = 0, *m*_A_ = 0) (**Fig. 2, 3, S3**). As with pluripotent altruists, both increasing colony- and altruist- mortality promoted the evolution of longer lifespans in reproductives compared to altruists (**Fig. 2, 3**). However, a steep increase in reproductives lifespan was not detectable as populations died out when altruist mortality exceeded an intermediate value (in our model when *m*_A_ > 0.5) (**Fig. 2, 3, S3**). This also implies that species with totipotent altruists and high extrinsic mortality are difficult to evolve. Comparing totipotent with pluripotent scenarios for the same mortality condition, the lifespan and age-specific survival of reproductives, and especially of altruists, was always higher in the reproductives with totipotent altruists than those with pluripotent altruists (**Fig. 2, S2, S3**). For example, at *m*_A_ = 0.5, reproductives and altruists in totipotent scenarios evolved respective lifespans of around 9 years and 5.5 years, while the corresponding lifespans in the pluripotent scenario were 3.2 years and 1.5 years.

### Effects of extrinsic mortality on relatedness

When altruists were sterile, neither *m*_A_ nor *m*_C_ affected the relatedness between reproductives and altruists, which was around 0.5 (**Fig. 4, statistical results see Data S2**). However, in scenarios where altruists could gain at least some direct fitness (pluripotent and totipotent), relatedness was typically much higher than 0.5 due to inbreeding when altruists inherit the natal breeding position (**Fig. 4**). For both scenarios with pluripotent and totipotent altruists, the relatedness pattern was very similar for *m*_A_ ≤ 0.5; for higher *m*_A_, the scenario with totipotent altruists were non-viable (see above). Relatedness was above 0.9 and slightly declined with both *m*_A_ and *m*_C_ (**Fig. 4**). For the scenario with pluripotent altruists, there was a considerable drop towards 0.5 when *m*_A_ surpassed 0.7 (**Fig. 4**). This drop (roughly) coincides with the steep increase in the lifespan of reproductive (**Fig. 2**).

**Figure 4.**
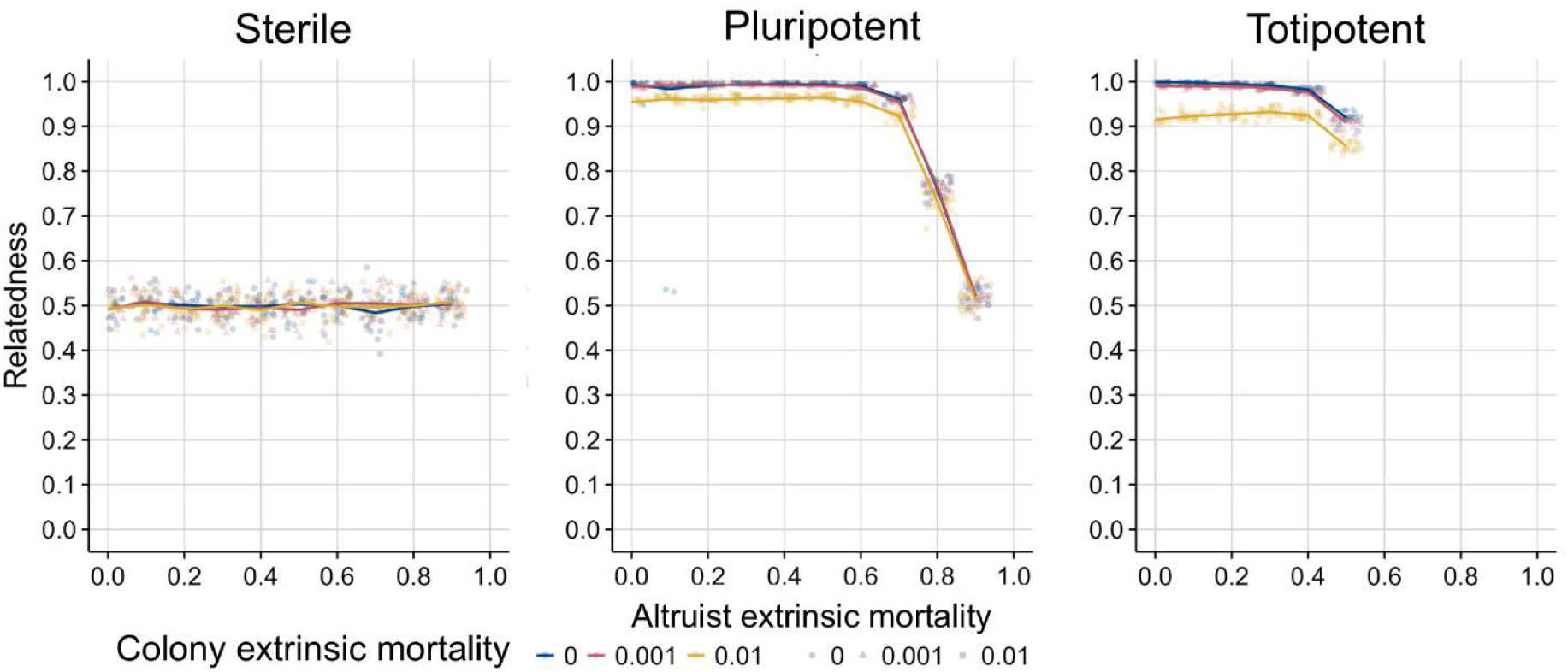
Effects of altruist-specific (*m*_A_) and colony-specific extrinsic mortality (*m*_C_) on reproductive-altruist relatedness across the three sociality scenarios. Different colours indicate different levels of *m*_C_. Each dot represents the relatedness estimated from a single run (*n* = 20 runs per parameter setting). Lines connect the predicted relatedness values obtained from beta regression analysis.

## Discussion

Our models revealed that the reproductive potential of altruists strongly affected lifespan evolution of both altruists and reproductives (**Fig. 2**). In addition, when altruists had reproductive options, by dispersing or inheriting the natal breeding position, extrinsic mortality was very important in explaining lifespan evolution (**Fig. 2b, c**).

### The altruists’ reproductive potential matters for lifespan evolution and it interacts with extrinsic mortality

Altruist sterility made a marked difference on lifespan evolution, resulting in qualitatively different results compared to scenarios in which altruists could gain direct fitness (pluripotent and totipotent altruists). When altruists were sterile, (i) reproductives always outlived altruists, regardless of extrinsic mortality, (ii) the reproductive to altruist lifespan ratio was very high (10-20fold) and (iii) relatedness was constantly around 0.5 (**Fig. 2, 3, 4**). This strong effect of sterility on lifespan evolution aligns with recent theoretical studies that also showed that worker sterility can drive the evolution of long lifespans in social insect queens, supporting the robustness of our results (Kreider *et al*., 2021; Kramer *et al*., 2022). Furthermore, our analyses showed that this also applies for high rates of extrinsic mortality, which have not been analysed in the former studies.

Our results for sterile altruists fundamentally differ compared to both scenarios with non-sterile altruists. Here, lifespan evolution strongly depended on extrinsic mortality and relatedness between reproductives and altruists varied due to mortality-dependent natal nest inheritance and inbreeding (**Fig. 2, 3**). Minor differences occurred between totipotent and pluripotent systems. The most striking is that totipotent systems were non-viable when altruist extrinsic mortality exceeded 0.5 (**Fig. 2, 3**). This striking result was not revealed in former studies (Kreider *et al*., 2021; Kramer *et al*., 2022), as they investigated only relatively low mortality conditions. In totipotent systems, high extrinsic mortality led to a fast collapse of colonies as altruists could disperse and commonly died before they could inherit a colony. This suggests evolutionary constraints on the emergence of totipotent helpers in high-risk environments. Supporting this, termite species with totipotent workers typically nest inside wood, where they are exposed to lower extrinsic hazards, unlike species with foraging workers that are pluripotent or sterile and face higher risks (Korb, 2007; Korb & Thorne, 2017; Revely *et al*., 2024) (see also below).

### The effect of extrinsic mortality and relatedness in systems with non-sterile altruists

When altruists were non-sterile, reproductives generally evolved longer lifespans when altruists’ extrinsic mortality increased. How can we explain this apparently result? It is a consequence of direct and indirect effects between reproductives and altruists: First, in our models, non-sterile altruists can always inherit the natal breeding position, which undermines the importance of having long-lived reproductives. However, with increasing altruist mortality, *m*_A_, the probability of altruists inheriting declines. This selects for increased lifespans of reproductives. When *m*_A_ approaches 1 (only possible if altruists are pluripotent), the situation becomes functionally similar to that of the sterile altruist scenario. Pluripotent altruists will never inherit and reproductives evolve similar long lifespans as in the model with sterile altruists (**Fig. 2**). Second, when altruists rarely inherit the natal breeding position due to high *m*_A_, relatedness does less increase above 0.5 as there is no inheritance-caused inbreeding (**Fig. 4**). Yet, when *m*_A_ declines, relatedness builds up (**Fig. 4**). As relatedness increases the indirect fitness costs for reproductives to prevent increasingly related altruists from reproducing raise, selecting for shorter lifespans. Although our simulations do not allow to quantify the precise contribution of these indirect fitness costs, this interpretation is supported by the co-occurrence of the steep increase in reproductives’ lifespan when relatedness suddenly drops (**Fig. 2, 4**). This interpretation is also in line with results from Ronce and Promislow (2010) that kin competition reduces the strength of selection on survival and by Szilágyi et al. (2023) that declining relatedness can decrease the level of ageing; both studies investigated the evolution of ageing in a general non-sociality related context. Thus, indirect fitness aspects play an important role in understanding the evolution of shorter reproductives lifespans with decreasing *m*_A_. This relatedness-effect also explains why increased colony mortality, *m*_C_, fosters the evolution of reproductives’ lifespan, although this effect is less pronounced, especially when *m*_A_ is already high (**Fig. 2, 4**). The differences between the reproductive and altruist curves (**Fig. 2**) could be regarded as the evolutionary ageing costs of being an altruist due to increased extrinsic mortality of altruists. The phenomenon that extrinsic mortality effects lifespan evolution has been shown before (Kramer *et al*., 2022). Our models reveal extrinsic mortality associated relatedness as a major underlying mechanism.

### How do our model results reflect natural systems?

Our modelled scenarios reflect natural social systems. The scenario with totipotent altruists emulates the biology of cooperatively breeding birds and mammals, while all three scenarios are found in diploid social insects, termites (e.g., Korb & Heinze, 2016; Abbot & Rubenstein, 2017; Korb & Thorne, 2017; Revely *et al.,* 2021).

Cooperatively breeding birds and mammals are characterized by totipotent helpers that delay reproduction and often help their parents to raise siblings (Jennions & Macdonald, 1994; Cockburn, 1998; Taborsky, 2021; García-Ruiz *et al*., 2022; Ben Mocha *et al*., 2023). In later breeding seasons, the helpers may inherit the breeding position or they can disperse and breed elsewhere. For social systems like the naked mole rat (*Heterocephalus glaber*), only few males and one female reproduce within a group/colony, while other individuals help to raise related young and wait to inherit the breeding position or disperse (Bromham & Harvey, 1996; Braude, 2000). In addition, helpers (except for defenders) experience no high extrinsic mortality within the nest (e.g., Bromham & Harvey, 1996; Buffenstein, 2005). Resembling our model with totipotent altruists for such conditions, reproductives and altruists (i.e., breeders and nonbreeders) of the naked mole rat have similar longevity (Buffenstein, 2005).

In other cooperative breeders, inheritance options of offspring are more limited due to strong inbreeding avoidance. For example, in birds, helpers generally can only become breeders at the natal nest, when the potential mate is a non-relative (Koenig & Haydock, 2004; Nelson-Flower *et al*., 2012). This limits the build-up of relatedness. However, in line with our models, a recent study showed that reduced relatedness due to reproductive queuing in cooperative breeders can facilitate the evolution of longer lifespans (Kreider *et al*., 2022). Furthermore, the discrepancy between helpers’ and breeders’ lifespan in cooperatively breeding vertebrates is never as pronounced as in social insects with reduced reproductive potential (e.g. Downing *et al*., 2015; Zhu *et al*., 2023; Korb & Nehring, 2024), as predicted by our models. One caveat of our model is the assumption that reproductives are well-protected and do not experience extrinsic mortality, except when the entire colony is eliminated by external hazards (i.e., when *m*_C_ > 0). This may not accurately reflect some cooperative breeders, such as birds and mammals, where breeders generally still experience considerable extrinsic mortality.

In termites, we find all three modelled social scenarios (Korb & Hartfelder, 2008; Korb & Heinze, 2016; Revely *et al*., 2021). All termites are eusocial due to the presence of sterile soldiers. Yet, workers’ reproductive potential varies across species from (i) totipotent workers, which can inherit the breeding position or develop into dispersing sexuals, via (ii) pluripotent workers, which can inherit but not disperse, to (iii) sterile workers (Korb & Hartfelder, 2008; Roisin & Korb, 2011; Korb & Thorne, 2017; Revely *et al*., 2021). Comparing our model results with ecology and life history data of termites reveals striking congruencies. First, termite species with totipotent workers are characterized by low extrinsic mortality of workers because they typically do not forage. Instead, they sit well-protected in a piece of wood (generally a dead tree; wood-dwellers), which is their food-source and shelter. The occurrence of risky foraging of workers is associated with a loss of reproductive potential in termites (e.g., Korb, 2007; Revely *et al*., 2024). Our models can explain this striking pattern in termite biology (i.e., the loss of totipotency with the occurrence of foraging): populations with totipotent workers and high extrinsic worker mortality die out and cannot evolve (**Fig. 2c**).

Second, pluripotent and sterile termite workers always experience relatively high extrinsic mortality as they are foraging. In line with the model, termite reproductives outlive workers (Korb & Thorne, 2017; Elsner *et al*., 2018; Monroy Kuhn *et al*., 2021; Korb & Nehring, 2024). The conditions, under which altruists evolve longer lifespans than reproductives (pluripotency and low extrinsic mortality), do not occur in termites.

Third, the first comparative analyses of longevity data of queens and workers in termites reveal a very similar pattern to that found in the models. When comparing queen and worker longevity data across totipotent, pluripotent, and sterile workers, the longevity ratio strikingly increases with sterility (Korb & Nehring, 2024). In addition, like in our models, this pattern is largely driven by sterile workers which have much shorter lifespans than those that can still reproduce (**Fig. 2**).

To conclude, our results stress the importance of considering both the reproductive potential of altruists and extrinsic mortality to understand the evolution of the observed association between longevity and sociality in nature. We show that the evolutionary causes of lifespan variations are different in systems with sterile altruists compared to system in which altruists can still reproduce and gain direct fitness. This is largely due to social, indirect fitness effects in the latter, where a long lifespan of reproductives effects the fitness of offspring altruists, thus potentially causing indirect fitness costs to the reproductive. Accordingly, lifespans evolution of reproductives is modulated by relatedness to (non-sterile) offspring, and relatedness here is affected by extrinsic mortality. This supports the notion that altruist sterility makes a qualitative difference in evolution (Bernadou *et al*., 2021; Bourke, 2023). Our study reveals how sociality and extrinsic mortality interact as drivers of the evolution of lifespan, thus explaining longevity variation in social animals.

## Methods

### Model design

#### Life cycles implemented in the modelled sociality scenarios

We designed three discrete-time, individual-based simulation models based on the fundamental life histories of diploid social animals that are characterized by reproductive altruism (e.g., cooperative breeders and termites). The modelled sociality scenarios differ in the degree of reproductive altruism exhibited by the altruists, corresponding to the three different altruist reproductive potentials (sterile, pluripotent, and totipotent; **Fig. 1**). Each simulation model began with *N*_start_ monogamous social groups/colonies that were founded by genetically identical reproductives without altruists present.

Within each timestep (year), each reproductive produces gametes and during gametogenesis random mutations occur. The two gametes from the parents then form a zygote. The fecundity of the reproductives depended only on the number of altruists. The expected number of zygotes produced, is a logistic function of colony size *n* (i.e., the number of altruists):

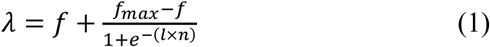

where *f*, together with *f*_max_ which is the maximum fecundity of the reproducing female, determines the baseline fecundity of the reproducing female when no altruists are present (equivalent to the direct fitness contribution within the inclusive fitness framework). *l* is a constant that modifies the rate with which fecundity of the reproducing female increases with the number of altruists (reflecting the indirect fitness of altruists). The realized number of eggs produced is sampled from a Poisson distribution with the mean equalling to *λ*. There are two types of zygotes, altruist zygotes and reproductive zygotes. All reproductive zygotes are destined to become dispersers, while the destiny of altruist zygotes depends on the reproductive potential of altruists (**Fig. 1**). When altruists are sterile, altruist zygotes are unable to disperse or inherit the nest. When altruists are pluripotent, altruist zygotes are unable to become dispersers but can still inherit the nest after reaching maturity. In both cases, reproductives first produce altruist zygotes and after colony size reached *N*_min_, they start to produce reproductive zygotes with a fixed probability of *d*. When altruists are totipotent (e.g., cooperative breeders), reproductives only produce altruist zygotes, and all zygotes first develop into immature altruists. Once these altruists reach sexual maturity (definition see below), they may become dispersers every year with a fixed probability of *d* following a Bernoulli distribution. If a mature altruist does not disperse, it has a chance to transition into a replacement reproductive and inherit the nest if the same-sex reproductives dies. Otherwise, the totipotent altruist remains an altruist.

Each year, individuals face mortality due to ageing (i.e., measured as age-specific intrinsic survival) and extrinsic hazards (i.e., random age-independent, extrinsic mortality). Individuals die with probabilities following a Bernoulli distribution according to the type of individuals (i.e., reproductive or altruist) and their evolved age-specific intrinsic survival *S^type^_age_* and extrinsic mortality *m*_A_ and *m*_R_ for altruists and reproductives, respectively (parameter values see **Table 1**). Individuals’ age increases by one year only if they survive to the following year.

**Table 1.** Parameters settings.

| **Category** | **Parameter** | **Definition** | **Values** |
|---|---|---|---|
| mutation related | *µ* | mutation probability per gene | 0.01 |
|  | *b* | mean of mutational effect size | -0.2 for genes controlling age-specific survival<br>0 for the gene that controls relatedness |
|  | *σ* | standard deviation of mutational effect size | 0.4 |
| individual design | *a*<sub>max</sub> | maximum age an individual can get | 20 |
|  | *m*<sub>A</sub> | probability of dying due to random age-independent extrinsic hazards for altruists every year | 0-1 |
|  | *m*<sub>R</sub> | probability of dying due to random age-independent extrinsic hazards for reproductives every year | 0 |
|  | *m*<sub>C</sub> | probability of dying due to random age-independent extrinsic hazards for the colony every year | 0, 0.001, 0.01 |
|  | *x*<sub>start</sub> | initial survival values at all ages | 3.2 |
| dispersal related | *a*<sub>m</sub> | age at maturity | 2y for sterile and pluripotent model<br>4y for totipotent model |
|  | *d* | probability that an individual will disperse | 0.1 |
|  | *m*<sub>d</sub> | probability of dying during dispersal every year | 0.8 |
| reproduction related | *f* | determinant of initial fecundity of the reproductive per year without workers | 20 |
|  | *f*<sub>max</sub> | max number of eggs that a reproductive can lay | 80 |
|  | *l* | regulator of fitness benefits for the reproducing reproductive per altruist | 0.2 |
| colony related | *N*<sub>start</sub> | number of colonies at the beginning | 1000 |
|  | *N*<sub>max</sub> | max number of colonies allowed in a population | 1000 |
|  | *N*<sub>min</sub> | minimum number of altruists required for colonies to start producing reproductive zygotes | 20 |
|  | *t* | number of timesteps to run | 100000y |

Individuals reach maturity when they reach the age of maturity *a*_m_ (**Table 1**), after which they are able to disperse or inherit the nest every year. Note that sterile altruists do not mature. After reaching maturity, individuals face three paths (**Fig. 1**). First, they can disperse to establish new colonies (become dispersers). This applies to reproductives in models with sterile or pluripotent altruists, and to altruists in the model with totipotent altruists. Dispersers die due to extrinsic hazards with a probability of *m*_d_ following a Bernoulli distribution. Second, they can become replacement reproductives and inherit the nest if the same-sex reproductive died. This applies to altruists in the model with totipotent or pluripotent altruists (see **Fig. 1**). In these two models, a mature altruist of the same sex as the dead reproductive, is picked randomly to become the replacement reproductive, regardless of their age. Third, they can stay in the nest and help the reproductives. This applies to altruists in all three scenarios.

At the end of the year, colonies face mortality due to either missing reproductives or being killed by an extrinsic hazard, like a thunderstorm. The former that reproductives are missing can happen when a reproductive dies (in the scenario with sterile altruists) or when there are no mature altruists to replace a dead reproductive (in the scenario with totipotent and pluripotent altruists). The latter that colonies are killed by an extrinsic hazard happens with a probability *m*_C_ (i.e., colony-specific extrinsic mortality) following a Bernoulli distribution. Colonies’ ages increase by one year if they survive to the following year. If a colony dies, it is removed from the population and a new colony is recruited from the dispersers produced by all the colonies from the current year. A female disperser and a male disperser are randomly chosen to found a new colony. New colonies are recruited until the population size (i.e., the number of colonies) reached a limit of *N*_max_. Detailed parameter values are provided in **Table 1**.

#### Implementation of the evolution of ageing in the model

As all individuals are diploid, each individual carries two sets of alleles, one inherited from the mother and the other from the father. A single allelic set is a vector that contains forty-one numerical values with each number representing an allele. Each value in the vector represents an allelic value, *x_age_^type^*, that can be transformed to the intrinsic survival probability of the specific-typed individual at a specific age (i.e., see **Equation 2**), except for the last number. The last value in the vector represents the value of a neutral allele from which relatedness between individuals can be calculated later. There are two types of individuals (the altruists and the reproductives) and twenty age classes in our models. The first twenty alleles control age-specific survival from age one to age twenty for altruists. The second twenty alleles control age-specific survival from age one to age twenty for reproductives. The allele values that reflect intrinsic survival and relatedness of an individual are finally determined by the average allele values of both the maternal and paternal allelic sets, reflecting co-dominance of maternal and paternal inheritance.

The allelic values across all ages are initialized using *x*_start_. Ageing is modelled as a result of accumulation of deleterious mutations. During gametogenesis, random mutations occur for each gene independently with a probability of *µ* following a Bernoulli distribution. The effect of the mutation is sampled from a Gaussian distribution with a mean value of *b* and standard deviation *σ* (**Table 1**).

### Simulations

The model was implemented in C++ and compiled on a BwForCluster using g++ 12.1. Each model was simulated 20 times for each parameter setting and ran for *t* timesteps to reach quasi-equilibrium. All data were visualised in R (version 4.3.0) using ggplot2 (Wickham, 2016), ggpubfigs (Steenwyk & Rokas, 2021).

### Estimation of lifespan, age-specific survival, and relatedness

At the end of each simulation, we retrieved the allelic sets of all individual female reproductives and a randomly chosen immature female altruist from each colony. The allelic value at each locus, except for the relatedness allele, were transformed into the age-specific probability of intrinsic survival for the specific type of individual via a logistic function (**Equation 2**).

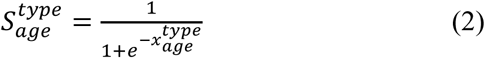

Using the age-specific survival probabilities, we calculated accumulative survival probabilities using the function cumprod() function from R. The evolved lifespan was calculated as the sum of the accumulative survival probabilities at all ages. Lifespan ratios, indicators of lifespan divergence between reproductives and altruists, were calculated by dividing the mean of reproductive’s lifespan by that of the altruist. To calculate relatedness, we output the relatedness alleles of the female reproductive and a randomly selected female altruist from each colony, and calculated the Pearson correlation coefficient of the relatedness allele between them. It is important to note that we did not incorporate sex-specific alleles in our models; therefore, the relatedness between the female reproductive and the female altruist represents the general relatedness between reproductives and altruists.

## Statistical analysis

To investigate the effect of individual types, *m*_A_ and *m*_C_ on lifespan (scaled relative to the maximum lifespan) and relatedness, we performed Beta regression separately for each sociality scenario using the “betareg” function (Cribari-Neto & Zeileis, 2010). The emmeans() function from the R package emmeans (Lenth, 2024) was used to estimate marginal means of lifespan and relatedness for each combination of individual type, *m*_A_ and *m*_C_ obtained from the regression. Subsequently, we used the pairs() function to conduct pairwise comparisons within each *m*_C_ setting between different individual types and *m*_A_ values, with a Tukey adjustment for multiple comparisons. For more details, please see **Supplementary Methods**.

## Acknowledgements

We thank Jonathan Henshaw for comments on an earlier version of the manuscript. We acknowledge computational support by the state of Baden-Württemberg through bwHPC and the German Research Foundation (DFG) through grant INST 35/1597-1 FUGG. This research was performed under two DFG grants (KO1985/25-1 and KO1895/28-1: 493354423), one within the Research Unit FOR2281.

## Author contributions

J.K. and I.P. conceptualized the study. All authors were involved in designing the model. J.K. and I.P. acquired the funding. S.L. and I.P. implemented the model and performed the analysis. All authors were involved in interpreting the data. S.L. and J.K. drafted the manuscript, and all authors revised it. All authors approved the final submission.

## References

Abbot, P. & Rubenstein, D.R. (2017) Comparative social evolution. Cambridge University Press.

Abrams, P. A. (1993) Does increased mortality favor the evolution of more rapid senescence? Evolution, 47, 877–887.

Ben Mocha, Y., Scemama de Gialluly, S., Griesser, M. & Markman, S. (2023) What is cooperative breeding in mammals and birds? Removing definitional barriers for comparative research. Biol. Rev. Camb. Philos. Soc., 98, 1845–1861.

Bernadou, A., Kramer, B.H. & Korb, J. (2021) Major evolutionary transitions in social insects, the importance of worker sterility and life history trade-offs. Front. Ecol. Evol., 9, 732907.

Bourke, A.F.G. (2007) Kin selection and the evolutionary theory of aging. Annu. Rev. Ecol. Evol. Syst., 38, 103–128.

Bourke, A.F.G. (2023) Conflict and conflict resolution in the major transitions. Proc. R. Soc. B, 290.

Braude, S. (2000) Dispersal and new colony formation in wild naked mole-rats: evidence against inbreeding as the system of mating. Behav. Ecol., 11, 7–12.

Bromham, L. & Harvey, P.H. (1996) Behavioural ecology: Naked mole-rats on the move. Curr. Biol., 6, 1082–1083.

Buffenstein, R. & Jarvis, J.U.M. (2002) The naked mole rat--a new record for the oldest living rodent. Sci. Aging Knowledge Environ., 2002, pe7–pe7.

Buffenstein, R. (2005) The naked mole-rat: A new long-living model for human aging research. J. Gerontol. A Biol. Sci. Med. Sci., 60, 1369–1377.

Caswell, H. (2007) Extrinsic mortality and the evolution of senescence. Trends Ecol. Evol., 22, 173– 174.

Cockburn, A. (1998) Evolution of helping behavior in cooperatively breeding birds. Annu. Rev. Ecol. Syst., 29, 141–177.

Cribari-Neto, F. & Zeileis, A. (2010) Beta regression in R. J. Stat. Softw., 34, 1–24.

Dammann, P. & Burda, H. (2006) Sexual activity and reproduction delay ageing in a mammal. Curr. Biol., 16, R117–R118.

Dammann, P., Šaffa, G. & Šumbera, R. (2022) Longevity of a solitary mole-rat species and its implications for the assumed link between sociality and longevity in African mole-rats (Bathyergidae). Biol. Lett., 18, 20220243.

Day, T., & Abrams, P. A. (2020) Density dependence, senescence, and Williams’ hypothesis. Trends Ecol. Evol, 35, P300–302.

de Vries, C., Galipaud, M. & Kokko, H. (2023) Extrinsic mortality and senescence: a guide for the perplexed. Peer community J., e29.

Downing, P.A., Cornwallis, C.K. & Griffin, A.S. (2015) Sex, long life and the evolutionary transition to cooperative breeding in birds. Proc. Biol. Sci., 282, 20151663.

Elsner, D., Meusemann, K. & Korb, J. (2018) Longevity and transposon defense, the case of termite reproductives. Proc. Natl. Acad. Sci., 115, 5504–5509.

Flatt, T. & Partridge, L. (2018) Horizons in the evolution of aging. BMC Biol., 16, 1–13.

García-Ruiz, I., Quiñones, A. & Taborsky, M. (2022) The evolution of cooperative breeding by direct and indirect fitness effects. Sci. Adv., 8, 7853.

Hamilton, W.D. (1964) The genetical evolution of social behaviour. II. J. Theor. Biol., 7, 17–52.

Hamilton, W.D. (1966) The moulding of senescence by natural selection. J. Theor. Biol., 12, 12–45.

Hammers, M., Kingma, S.A., Spurgin, L.G., Bebbington, K., Dugdale, H.L., Burke, T., et al. (2019) Breeders that receive help age more slowly in a cooperatively breeding bird. Nat. Commun., 10, 1301.

Heinze, J., & Schrempf, A. (2012) Terminal investment: individual reproduction of ant queens increases with age. PLoS One, 7, e35201.

Jaimes-Nino, L.M., Heinze, J. & Oettler, J. (2022) Late-life fitness gains and reproductive death in *Cardiocondyla obscurior* ants. Elife, 11.

Jennions, M.D. & Macdonald, D.W. (1994) Cooperative breeding in mammals. Trends. Ecol. Evol., 9, 89–93.

Keller, L. & Genoud, M. (1997) Extraordinary lifespans in ants: A test of evolutionary theories of ageing. Nature, 389, 958–960.

Koenig, W.D. & Haydock, J. (2004) Incest and incest avoidance. In Ecology and Evolution of Cooperative Breeding in Birds. Cambridge University Press, pp. 142–156.

Korb, J. (2007) Workers of a drywood termite do not work. Front. Zool., 4, 1–7.

Korb, J. & Hartfelder, K. (2008) Life history and development--a framework for understanding developmental plasticity in lower termites. Biol. Rev. Camb. Philos. Soc., 83, 295–313.

Korb, J. & Heinze, J. (2016) Major hurdles for the evolution of sociality. Annu. Rev. Entomol., 61, 297–316.

Korb, J. & Nehring, V. (2024) Social living and life history evolution, with a focus on ageing and longevity. In Life History Evolution: Traits, Interactions, and Applications (ed. by Segoli, M. & Wajnberg, E.). pp. 155–174.

Korb, J. & Thorne, B. (2017) Sociality in termites. In Comparative Social Evolution. (ed. by Abbot, P. & Rubenstein, D.). pp. 124–157.

Kramer, B.H., Doorn, G.S. Van, Weissing, F.J. & Pen, I. (2016) Lifespan divergence between social insect castes: Challenges and opportunities for evolutionary theories of aging. Curr. Opin. Insect Sci., 16, 76–80.

Kramer, B.H., Doorn, G.S. van, Arani, B.M.S. & Pen, I. (2022) Eusociality and the evolution of aging in superorganisms. Am. Nat., 200, 63–80.

Kreider, J.J., Pen, I. & Kramer, B.H. (2021) Antagonistic pleiotropy and the evolution of extraordinary lifespans in eusocial organisms. Evol. Lett., 5, 178–186.

Kreider, J.J., Kramer, B.H., Komdeur, J. & Pen, I. (2022) The evolution of ageing in cooperative breeders. Evol. Lett., 6, 450–459.

Lenth, R. V. (2024) emmeans: Estimated marginal means, aka least-squares means.

López-Otín, C., Blasco, M.A., Partridge, L., Serrano, M. & Kroemer, G. (2013) The hallmarks of aging. Cell, 153, 1194–1217.

Maynard Smith, J. (1964) Group selection and kin selection. Nature, 201, 1145–1147.

Medawar, P.B. (1952) An unsolved problem of biology.

Monroy Kuhn, J.M., Meusemann, K. & Korb, J. (2021) Disentangling the aging gene expression network of termite queens. BMC Genomics., 22, 1–17.

Moorad, J., Promislow, D. & Silvertown, J. (2019) Evolutionary ecology of senescence and a reassessment of Williams’ “Extrinsic Mortality” hypothesis. Trends Ecol. Evol., 34, 519–530.

Moorad, J., Promislow, D. & Silvertown, J. (2020) George C. Williams’ problematic model of selection and senescence: time to move on. Trends Ecol. Evol., 35, 303–305.

Nelson-Flower, M.J., Hockey, P.A.R., O’Ryan, C. & Ridley, A.R. (2012) Inbreeding avoidance mechanisms: dispersal dynamics in cooperatively breeding southern pied babblers. J. Anim. Ecol., 81, 876–883.

Revely, L., Sumner, S. & Eggleton, P. (2021) The plasticity and developmental potential of termites. Front. Ecol. Evol., 9, 552624.

Revely, L., Eggleton, P., Clement, R., Zhou, C. & Bishop, T.R. (2024) The diversity of social complexity in termites. Proc. R. Soc. B 20232791.

Ronce, O. & Promislow, D. (2010) Kin competition, natal dispersal and the moulding of senescence by natural selection. Proc. R. Soc. B 277, 3659–3667.

Roper, M., Capdevila, P. & Salguero-Gómez, R. (2021) Senescence: Why and where selection gradients might not decline with age. Proc. R. Soc. B 288, 20210851.

Roper, M., Green, J.P., Salguero-Gómez, R. & Bonsall, M.B. (2023) Inclusive fitness forces of selection in an age-structured population. *Commun*. Biol., 6.

Steenwyk, J.L. & Rokas, A. (2021) ggpubfigs: Colorblind-friendly color palettes and ggplot2 graphic system extensions for publication-quality scientific figures. Microbiol. Resour. Announc., 10, 10– 1128.

Szilágyi, A., Czárán, T., Santos, M., & Szathmáry, E. (2023) Directional selection coupled with kin selection favors the establishment of senescence. BMC Biol., 21, 230.

Taborsky, M. (2021) Cooperative breeding. In Encyclopedia of Evolutionary Psychological Science. Springer, Cham, Cham, pp. 1473–1476.

Wickham, H. (2016) ggplot2. Wiley Interdiscip. Rev. Comput. Stat., 3, 180–185.

Williams, G.C. (1957) Pleiotropy, natural selection, and the evolution of senescence. Evolution (NY), 11, 398–411.

Zhu, P., Liu, W., Zhang, X., Li, M., Liu, G., Yu, Y., et al. (2023) Correlated evolution of social organization and lifespan in mammals. Nature Commun., 14, 372.

