## Supplementary Material for "Unveiling the impact of sociality on the evolution of longevity"

#### Supplementary method

To model the effect of the individual type (i.e., whether individuals are reproductives or altruists) and $m_A$ on lifespan, we first divided lifespan by the maximum lifespan (i.e., 20) to transform it into a proportion in the open interval (0, 1). We then calculated the mean proportion value for each individual type in each simulation with different values of $m_A$, $m_C$ and for each sociality scenario (i.e., whether altruists were sterile, pluripotent or totipotent). Then, beta regression was performed for each sociality scenario and each $m_C$ value separately. Lifespan was modelled as a function of $m_A$, the type of individuals, and their interaction. Note that the interaction term was included in the model as we expected that the effect of $m_A$ differs between reproductives and altruists. Similarly, relatedness was modelled as a function of $m_A$, $m_C$ and their interaction term for each sociality scenario separately.

### Supplementary results

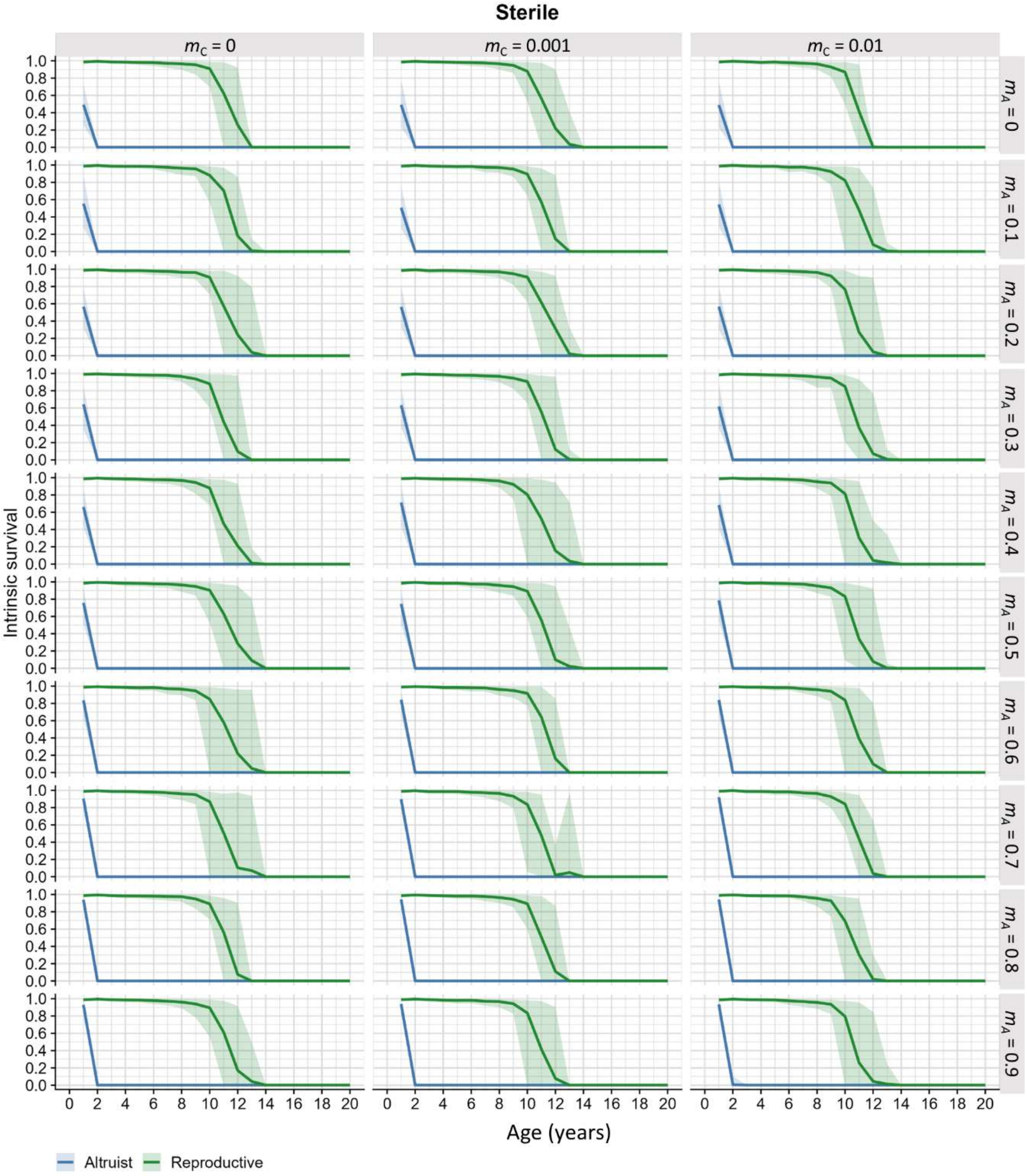


**Figure S1**. **The evolved age-specific intrinsic survival (i.e., the probability of surviving to the next year) for the scenario with sterile altruists.** Curves represent mean survival values of all simulation runs (n = 20), and shaded areas represent 95% quantiles across all simulation runs (n = 20). Green represents reproductives, and blue represents altruists.

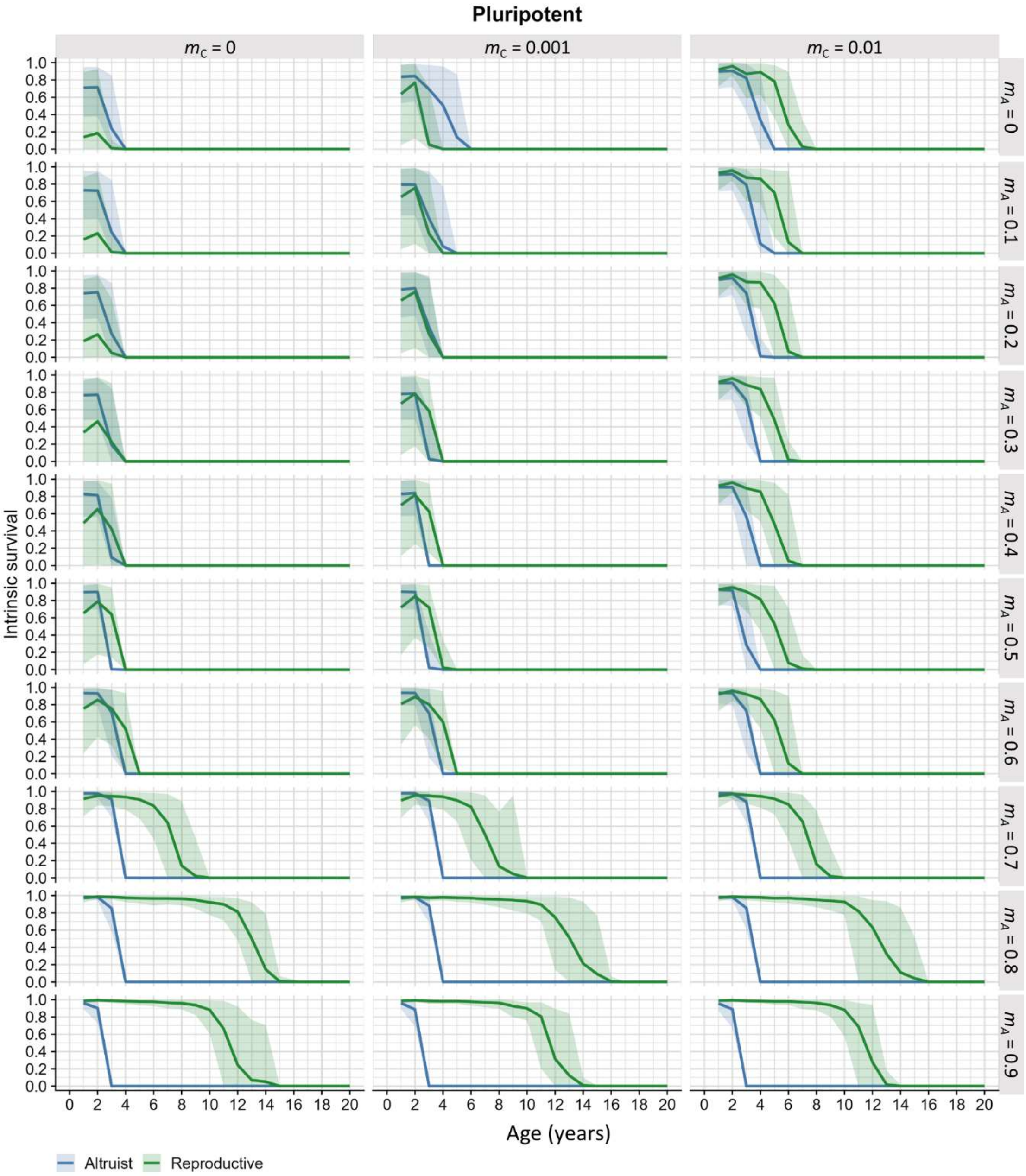


**Figure S2. The evolved age-specific intrinsic survival (i.e., the probability of surviving to the next year) for the scenario with pluripotent altruists.** Curves represent mean survival values of all simulation runs (n = 20), and shaded areas represent 95% quantiles across all simulation runs (n = 20). Green represents reproductives, and blue represents altruists.

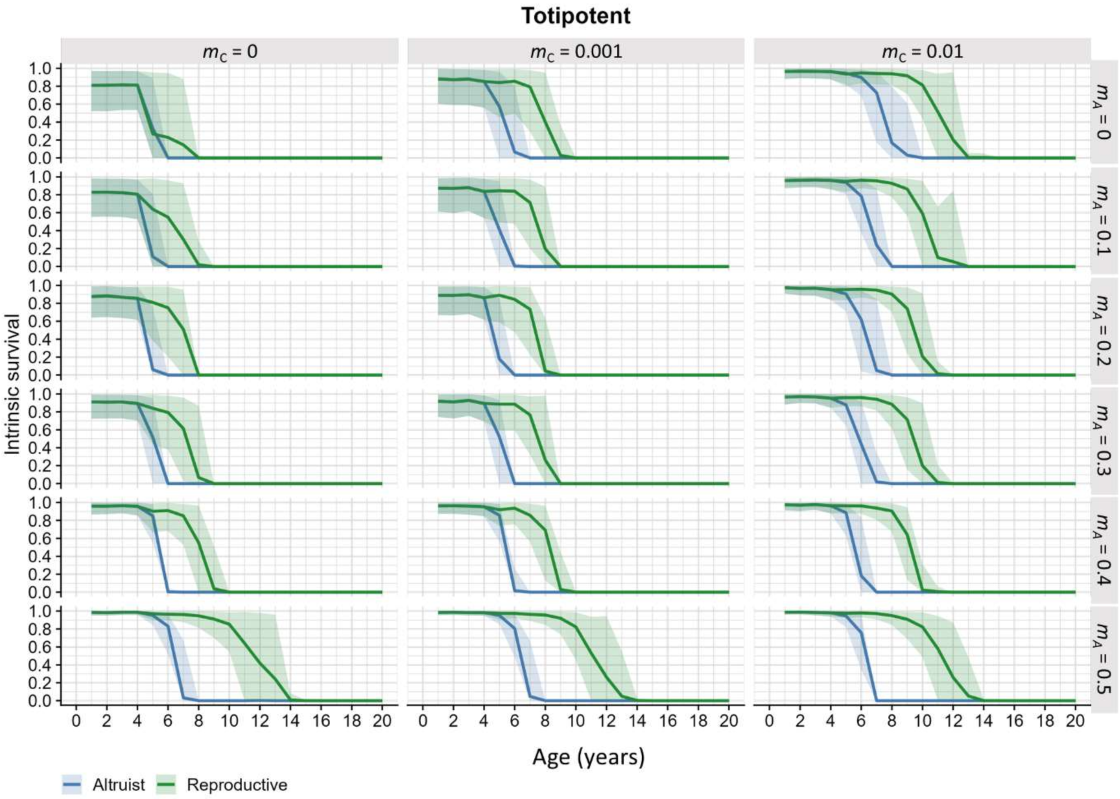


**Figure S3**. **The evolved age-specific intrinsic survival (i.e., the probability of surviving to the next year) for the scenario with totipotent altruists.** Curves represent mean survival values of all simulation runs (n = 20), and shaded areas represent 95% quantiles across all simulation runs (n = 20). Green represents reproductives, and blue represents altruists.
